# MadR regulates cell envelope mycolic acid homeostasis and virulence in *Mycobacterium marinum*

**DOI:** 10.64898/2026.12.03.771281

**Authors:** Athira Pullarakkattu Janardhanan, Eliza J. R. Peterson, Selva Rupa Christinal Immanuel, Jonathan K. Shanahan, Rachel E. Butler, Min Pan, Albel Singh, Chapparappu Mahabala Santosh Kumar, Graham R Stewart, Nagatoshi Fujiwara, Nitin S. Baliga, Apoorva Bhatt

## Abstract

The lipid-rich cell envelope of *Mycobacterium tuberculosis* and other mycobacterial species confers low permeability to many antimicrobials and plays an important role in pathogenesis. Major constituents of this hydrophobic structure are mycolic acids which are critical for cell envelope integrity, viability and virulence. While core pathways for mycolate biosynthesis have been deciphered, how mycobacteria modulate cell envelope mycolic acid content and chemistry in response to environmental cues remains largely unknown. Here, we show that loss of MadR, a repressor of mycolic acid desaturases, alters the mycolic acid composition of the cell envelope of the surrogate strain *Mycobacterium marinum*, with marked consequences for bacterial physiology including increased sensitivity to envelope stress and antimicrobials, impaired survival under oxygen limitation and significantly reduced virulence. The mutant accumulated desaturated mycolates and exhibited reduced surface hydrophobicity, and delayed and defective biofilm formation. Transcriptomic profiling revealed that in addition to the genes encoding aerobic desaturases DesA1 and DesA2, a third desaturase gene, *desA1_1*, was also the target of MadR. This additional desaturase shows a limited distribution among mycolic acid producing actinobacteria indicating a lineage specific regulatory mechanism. The altered mycolate composition in the *madR* mutant also compromised the bacterium in the host with reduced survival in macrophages, and the strain was attenuated in zebrafish larvae. Together, these findings establish MadR as a key checkpoint for mycobacterial cell envelope homeostasis and virulence.

**Significance:** How mycobacteria modulate cell envelope lipid content in response to changing environmental cues is poorly understood. Here we show that loss of MadR, a TetR family repressor, alters levels of mycolic acid desaturation in *Mycobacterium marinum*, a surrogate of the tubercle bacillus. The altered mycolate profile impacted the biology of the strain, with increased hydrophobicity, altered susceptibilities to some anti-mycobacterials, ability to survive hypoxia, and formation of biofilms. Furthermore, the MadR mutant strain was attenuated in a zebrafish model of infection underlining the critical role of MadR in mycobacterial virulence, and its potential as a secondary drug target for anti-TB therapy.

## Introduction

The mycobacterial cell envelope is a complex and unique structure primarily composed of lipids that play a crucial role in antibiotic tolerance, survival and pathogenicity. In pathogenic species such as *Mycobacterium tuberculosis*, the cell envelope is modified in response to host-derived stimuli. This unique architecture, dominated by long-chain fatty acids (up to C90) called mycolic acids, maintains the integrity of the envelope by forming a strong permeability barrier [1–3].

Mycolates are alpha-alkyl beta-hydroxy fatty acids, synthesised through the coordinated activity of the fatty acid synthases I and II (FAS-I and FAS-II), with the latter synthesising the longer merochain [4, 5]. Double bonds introduced into the meromycolate chain by desaturases serve as substrates for further modification, including cyclopropanation and oxygenation resulting in structurally diverse mycolates [4, 6]. These modifications play a crucial role in mycobacterial virulence [7] and stress resistance [8, 9]. Understanding how these desaturases are regulated is therefore critical for understanding mechanisms that control mycolic acid biosynthesis and cell envelope adaptation during infection.

There are very few transcriptional regulators identified that are known to regulate mycolic acid biosynthesis. These include FasR and MabR which regulate FAS-I and FAS-II respectively [10, 11]. Recently, we showed that MadR (mycolic acid desaturase regulator) regulates mycolic acid desaturation by controlling the expression of two mycolic acid aerobic desaturase encoding genes, *desA1* and *desA2* in response to cell envelope stress in *M. tuberculosis* and in the fast-growing *Mycobacterium smegmatis* [12, 13].

MadR is an evolutionarily conserved TetR family transcription factor [12, 13] that represses *desA1* and *desA2*. A systems biology analysis of pathogen and host during infection showed that MadR controls mycolic acid biosynthesis in *M. tuberculosis* during in vitro macrophage infection. Specifically, *desA1* and *desA2* were upregulated during active intracellular growth resulting in active mycolate synthesis but subsequently repressed as the bacteria transitioned into dormancy [12]. Furthermore, a *madR* null mutant of *M. smegmatis* showed accumulation of unsaturated mycolate species, and molecular studies with purified MadR showed that the repressor is in turn modulated by acyl-CoA pools [13], with long saturated acyl-CoAs relieving binding of MadR to *desA1* and *desA2* promoters resulting in elevated expression of both desaturase genes. While these initial studies have revealed potential molecular mechanisms of MadR-mediated repression of mycolic acid desaturation, the impact of MadR, by the modulation of mycolic acid composition, on the biology of mycobacteria, and its pathogenesis remained unaddressed. Here, we address this knowledge gap using a *madR* transposon insertion mutant of the poikilotherm pathogen, *Mycobacterium marinum* [14, 15], which is a close relative of *M. tuberculosis* and has a cell envelope lipid and mycolic acid composition that is nearly identical to that of *M. tuberculosis*.

## Results

### Loss of MadR results in accumulation of mycolic acids with double bonds in *M. marinum*

Given the association of MadR with mycolic acid desaturation in *M. smegmatis* [13], we first queried the effect of disruption of *madR* on the growth kinetics of *M. marinum* [13]. The *madR* mutant of *M. marinum* M with a disrupted *madR* gene (*madR*::Tn) did not show altered growth when compared to the parental WT strain (Fig. S1). Next, we examined the mycolic acid profile of wild type *M. marinum* M (WT), *madR*::Tn and complemented (*madR*::Tn_C) strains. Extracts of ^14^C labelled mycolic acid methyl esters (MAMEs) and fatty acid methyl esters (FAMEs) from the apolar lipids, and from delipidated cell pellets, were resolved using two-dimensional silver thin-layer chromatography (2D Ag-TLC). The second, AgNO_3_-containing dimension on the TLC plates enables the separation of heterogeneity in double bond formation in each subspecies, with those with more double bonds showing a retarded migration in the second direction. *M. tuberculosis* and *M. marinum*, both produce α-, methoxy- and keto-mycolic acids. Each of these subclasses are generated from an intermediate with two merochain double bonds that are further elaborated with cyclopropyl, methoxy or keto groups to yield the different mycolate subclasses. In addition to containing two cyclopropane rings, α-mycolic acids from *M. marinum* can also have mono-cyclopropanated, monounsaturated versions [16]. Single intense spots representing α-, methoxy- and keto-mycolates were observed in the 2D-TLC analysis of MAMEs from our *M. marinum* M strain (WT). By contrast, the *madR*::Tn mutant showed, in addition to the three subclass, multiple spots for each of these sub-species with a retarded mobility in the Ag-containing dimension, suggesting the presence of unsaturated mycolic acid species in the mutant. Wild-type 2D-TLC patterns were restored in the complemented strain indicating the observed changes in the transposon mutant were specifically due to the disruption of *madR* (Fig. 1).

**Fig. 1.**
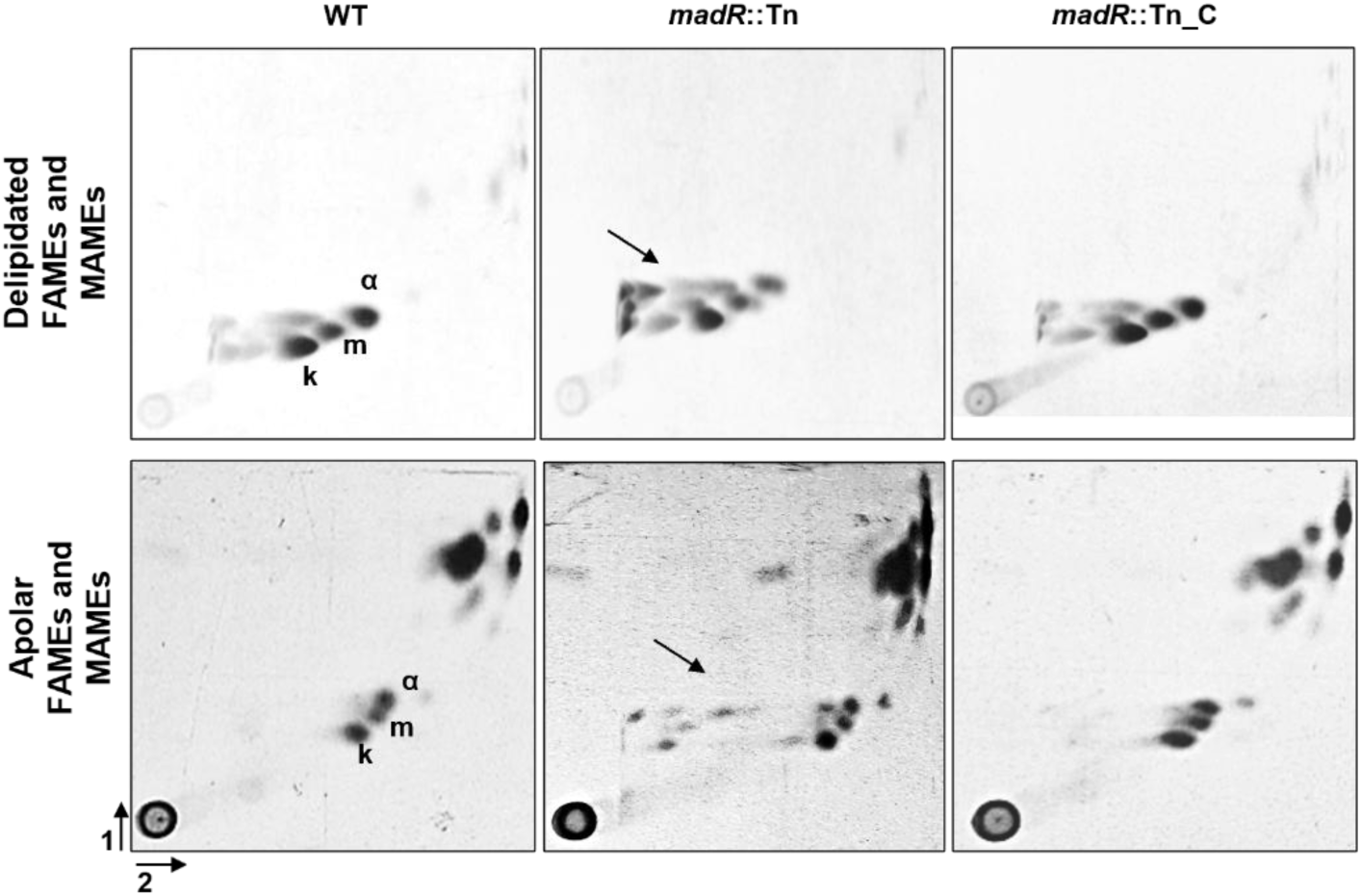
Loss of MadR results in altered mycolic acid desaturation in *M. marinum* M *madR*::Tn. Mycolic acid profiles of *M. marinum* M WT*, madR*::Tn *and madR*::Tn_C strains.^14^C-acetic acid labelled methyl esters of mycolic acids (MAMEs) and fatty acid methyl esters (FAMEs) from the delipidated cells and apolar lipid fractions were analysed by two-dimensional Ag-TLC (2D Ag-TLC) using two solvent systems; first direction -hexane:ethyl acetate (19:1 v/v) ran two times and the second direction -petroleum ether (60-80):diethyl ether (17:3 v/v) ran three times. n=3 biological replicates. Mycolic subclasses are as indicated: α, α-mycolates; m, methoxy-mycolates; k, keto-mycolates. Arrows indicate additional species corresponding to unsaturated MAMEs.

We then extracted unlabelled MAMEs from all three strains for further analysis by mass spectrometry. Matrix Assisted Laser Desorption/Ionization-Time of Flight/Mass Spectrometry (MALDI-TOF/MS) revealed the presence of mono- and di-unsaturated species for all three subclasses of mycolic acids in *madR*::Tn; however, there were no alterations in overall carbon chain length distributions across the strains (Fig. S2).

### MadR controls cell surface hydrophobicity

Altered cell surface hydrophobicity is proposed to have primed the evolution of *M. tuberculosis* via enhanced aerosol transmission [17]. Mycolic acid composition is a major determinant of mycobacterial cell envelope permeability and surface hydrophobicity [18]. Given the altered mycolic acid profiles in the cell envelope of the *madR*::Tn mutant, we investigated the relative cell surface hydrophobicity using Congo red uptake and hexadecane partitioning assays.

Congo red is an amphiphilic dye that has an affinity for lipid-rich hydrophobic regions of the envelope, and hexadecane is a non-polar hydrocarbon where hydrophobic cell fractions preferentially partition into the hydrocarbon phase enabling quantitative estimation of hydrophobicity [17, 19]. The *madR*::Tn mutant showed significantly reduced Congo red uptake compared to the WT strain (Fig. 2a). Consistent with this observation, *madR*::Tn showed a decreased hydrophobicity index in the hexadecane partitioning assay compared to WT (Fig. 2b). Hydrophobicity levels were restored in the *madR*::Tn_C strains to those comparable to the parental WT strain. These findings suggest that the loss of MadR results in a cell surface with increased hydrophobicity.

**Fig. 2.**
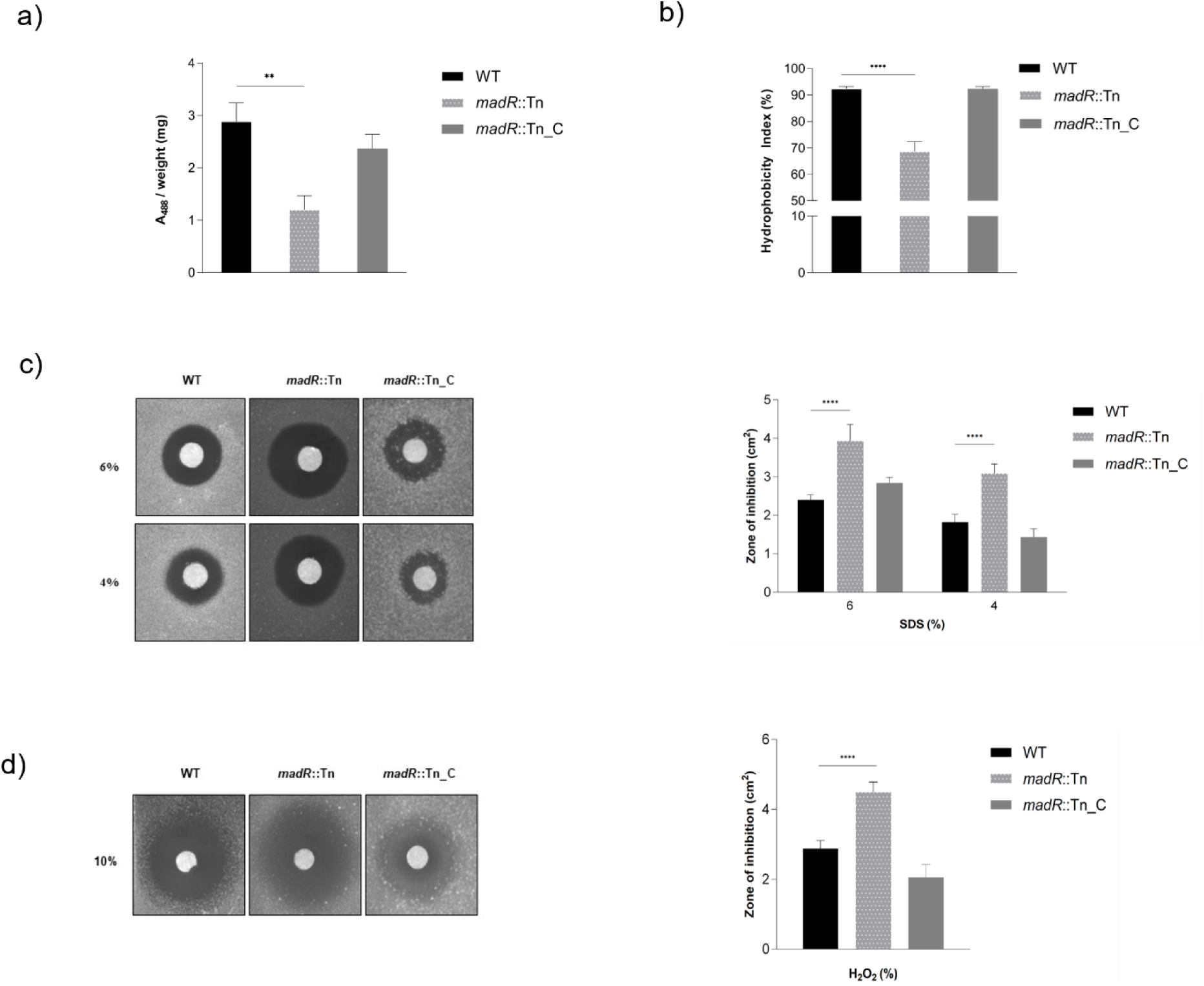
*madR* contributes to cell envelope hydrophobicity and stress resistance. *M. marinum* M WT*, madR*::Tn *and madR*::Tn_C strains were subjected to hydrophobicity analysis and in vitro stress assays. (a) Congo red uptake. Data represent mean ± SD, n=3 biological replicates. One-way ANOVA with Tukey’s multiple comparisons, **p<0.01. (b) Cell surface hydrophobicity determined by hexadecane-aqueous partitioning. Data represent mean ± SD, n=3 biological replicates. One-way ANOVA with Tukey’s multiple comparisons, **** p<0.0001. (c) SDS sensitivity was measured by disc diffusion assay using 6% and 4% SDS. Data represent mean ± SD, n=3 biological replicates. Two-way ANOVA with Šídák’s multiple comparisons, **** p<0.0001. (d) H_2_O_2_ sensitivity was measured by disc diffusion assay using 10% H_2_O_2_. Data represent mean ± SD, n=3 biological replicates. One-way ANOVA with Tukey’s multiple comparisons, **** p<0.0001.

### Loss of MadR affects sensitivity to stresses experienced by mycobacteria in host microenvironments

The altered mycolic acid composition and hydrophobicity of *madR*::Tn led us to query the potential role MadR may play in aiding mycobacteria counter environmental stresses. These include cell envelope stress [20, 21] and oxidative bursts [20, 22] as well as the ability to persist under hypoxic conditions and starvation [23]. We assessed the survival of *madR*::Tn when grown in vitro under conditions mimicking these stresses. First, we used sodium dodecyl sulphate (SDS) to induce cell envelope stress [20, 21]. Disc diffusion assays revealed that the *madR*::Tn were more sensitive to growth inhibition by SDS compared to the parental WT strain (Fig. 2c). Next, we tested the ability of *madR*::Tn to tolerate oxidative stress induced by H_2_O_2_. The *madR*::Tn strain showed decreased survival following exposure to 10% H_2_O_2_ compared to the WT strain. Sensitivities to both SDS and H_2_O_2_ were restored to WT levels in the mutant strain following complementation with *M. marinum madR* (Fig. 2d).

Our previous studies showed that *M. tuberculosis* MadR promotes cell wall remodelling by controlling *desA1* and *desA2* during early macrophage infection and reduces biosynthesis of mycolic acids on entry into dormancy [12]. We therefore assessed the ability of the *madR* mutant to survive conditions associated with dormancy; hypoxia and starvation. We first used a modified Wayne model, adapted to a 96-well format, to achieve in vitro hypoxia [24, 25]. Complete oxygen depletion was detected at day 5 indicated by the discolouration of methylene blue indicator in the media. While all strains showed a decrease in viability from this point, the reduction in viability was particularly marked in the *madR* mutant after 47 days suggesting an impairment in the ability to survive long term under hypoxia (Fig. S3). However, the *madR* mutant did not show any difference in the ability to survive under nutritional starvation (Fig. S4).

### MadR modulates susceptibility to RIF and INH in *M. marinum*

Alterations in mycolic acid composition have previously been shown to influence susceptibility to antibiotics that penetrate through the mycobacterial cell wall via distinct mechanisms [13, 26]. To determine whether the altered mycolate desaturation profiles observed in the *madR*::Tn strain, similarly impact antibiotic susceptibility, IC_50_ values for rifampicin (RIF) and isoniazid (INH) were determined by resazurin microplate assays. The *madR*::Tn strain showed a marked increase in susceptibility to RIF and higher IC_50_ values for INH compared to the WT strain. Susceptibilities to RIF and INH were restored to levels comparable to the WT in the complemented strain (Table 1). Together, these findings demonstrate that the disruption of *madR* differentially affects susceptibility to INH and RIF.

**Table 1.**
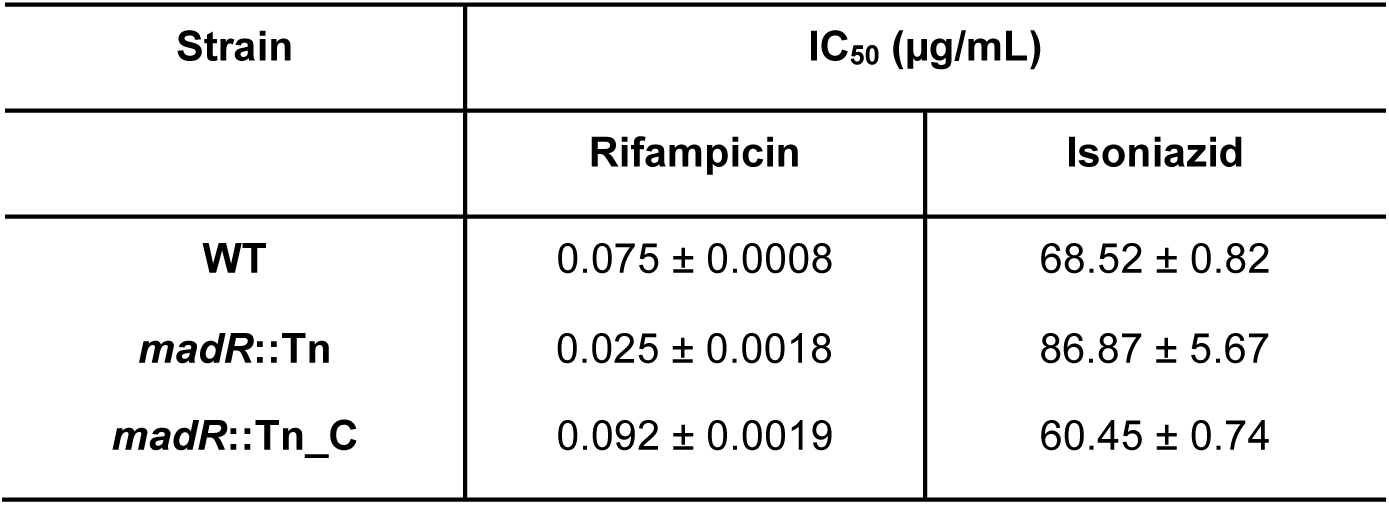
IC_50_ values of *M. marinum* M WT, *madR*::Tn and *madR*::Tn_C. IC_50_ values of rifampicin and isoniazid determined by resazurin microplate assays. Values represent mean ± SD of n=3 biological replicates. Statistical analyses were performed using ordinary one-way ANOVA on log_10_ transformed values with Tukey’s post-hoc test; n=3; RIF p < 0.0001 and INH p=0.0013.

### Biofilm formation and organisation requires functional MadR

Given the role of free mycolic acids in the formation of mycobacterial pellicle biofilm [27–29], we tested the ability of the *madR*::Tn mutant to form air-water pellicular biofilms. The *madR*::Tn strain exhibited a marked defect in biofilm formation compared to the WT strain. The WT strain formed biofilms with the characteristic wrinkled [30] surface at the air-liquid interface within 5 weeks of incubation. In contrast, the *madR*::Tn mutant formed a biofilm with a thinner pellicle. Biofilm formation was restored in the complemented strain (Fig. 3a). These observations suggested that *madR* function was required for biofilm formation and maturation.

**Fig. 3.**
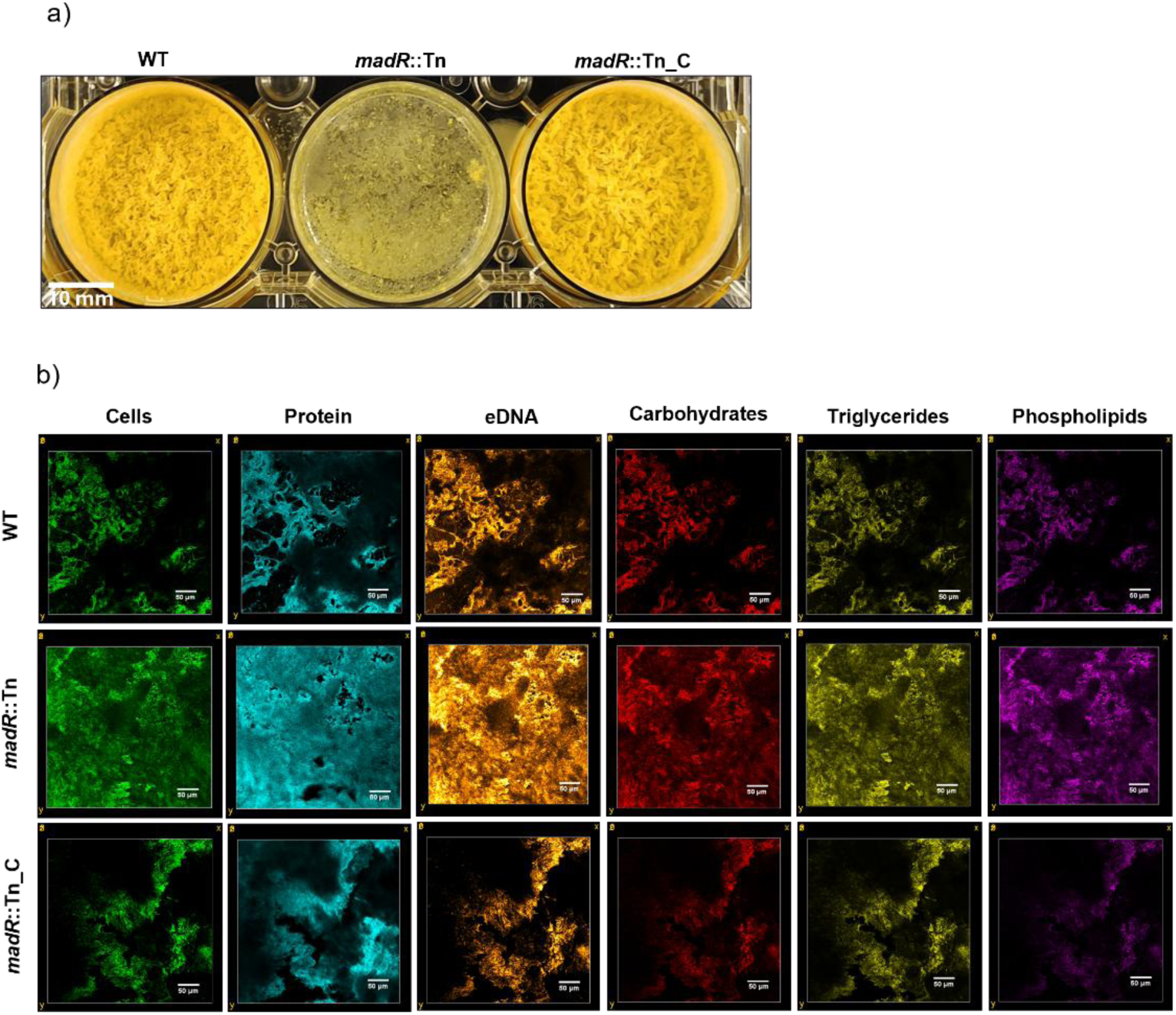
Loss of MadR impairs biofilm formation in *M. marinum* M. (a) Representative images of *M. marinum* M WT*, madR*::Tn, and *madR*::Tn_C pellicle biofilms grown in Sauton’s medium. Image taken after 7 weeks of incubation, n=3 biological replicates. Scale bar, 10 mm (applies to all wells). (b) Confocal laser scanning microscopy (CLSM) slice views of *M. marinum* M WT, *madR*::Tn and *madR*::Tn _C biofilms. Representative image of individual slice views (XY) showing bacterial cells (green) and individual extra cellular matrix (ECM) components. Biofilms were grown on poly-L-lysine coverslips for 7 weeks at 30°C. ECM components were stained with fluorescent dyes mentioned in Table S1. Images were acquired on a Leica DM18-CS confocal microscope using 20× dry objective. The images were reconstructed using the slice mode on the volume viewer in Fiji (ImageJ 2.16.0/1.54p). Channels for ECM are shown in the following colours: Cells (green), Protein (cyan), eDNA (orange), carbohydrates (red), triglycerides (yellow) and phospholipids (magenta). Depths of each representative z-stacks are: WT 64.00 µm, *madR*::Tn 43.00 µm and *madR*::Tn_C 64.05 µm. Channels were acquired sequentially to minimise spectral bleed through. Scale bar -50 µm; n=3 biological replicates.

To characterise whether MadR disruption alters the potential extracellular matrix (ECM) composition of the biofilms, we followed an approach we first used to characterise ECMs in biofilms of non-tuberculous mycobacteria [31, 32]. Confocal laser scanning microscopy (CLSM) was performed on biofilms of all three strains expressing recombinant mWasabi fluorescent protein, grown on poly-L-lysine coated coverslips. The biofilms on the coverslips were stained with fluorescent markers targeting potential ECM components proteins, eDNA, polysaccharides and lipids (Table S1). Representative CLSM images of individual ECM components revealed a visually distinct biofilm architecture between the *madR* mutant and the WT strains. Biofilms of the WT strain displayed an organised ECM indicative of a mature 3-dimensional biofilm structure. In contrast, the *madR* mutant showed a thinner and less structured biofilm suggesting a defect in biofilm maturation. The complemented strain showed a restoration of biofilm structure and the ECM signal comparable to those observed for biofilms of the WT strain (Fig. 3b). The volume reconstructions of all six fluorescent channels merged further confirmed the distinct biofilm architecture (Fig. S5).

Colocalization analysis was performed using Pearson’s correlation coefficient (r) and Mander’s coefficients, M1 and M2. Pearson’s correlation coefficient measures the linear correlation between two fluorescent signals, where r=1 indicates perfect correlation and r=0 indicates no correlation. Mander’s coefficient M1 represents the fraction of mWasabi signal overlapping with ECM component and M2 represents the fraction of ECM component signal overlapping with mWasabi [31]. Pearson’s correlation coefficient revealed no significant difference between individual ECM components across the strains (Table 2). However, a consistent trend towards reduced r values was observed in the *madR*::Tn. Two-way ANOVA combining the ECM components showed this difference as significant (WT vs *madR*::Tn p=0.0121) suggesting a less organised ECM relative to the bacterial cells in *madR*::Tn.

**Table 2.** Colocalization analysis of ECM components of *M. marinum* M WT, *madR*::Tn and *madR*::Tn_C biofilms. Pearson’s correlation coefficient (r) and Mander’s coefficients M1 and M2 represent normalised fluorescent signals of each ECM component relative to the mWasabi (bacteria) signal. Values represent mean of n=3 biological replicates. Statistical analysis were performed using ordinary one-way ANOVA with Tukey’s post-hoc test for individual ECM components and two-way ANOVA with Tukey’s post-hoc test for all ECM components combined.

| **ECM Component** | **Pearson’s correlation coefficient (r)** |  |  | **Mander’s coefficient** |  |  |  |  |  |
|  | **WT** | ***madR*::Tn** | ***madR*::Tn_C** | **WT** |  | ***madR*::Tn** |  | ***madR*::Tn_C** |  |
|  |  |  |  | **M1** | **M2** | **M1** | **M2** | **M1** | **M2** |
|---|---|---|---|---|---|---|---|---|---|
| **Protein** | 0.496 | 0.396 | 0.560 | 0.345 | 0.347 | 0.124 | 0.675 | 0.381 | 0.456 |
| **eDNA** | 0.840 | 0.796 | 0.849 | 0.533 | 0.914 | 0.271 | 0.959 | 0.335 | 0.959 |
| **Carbohydrates** | 0.831 | 0.795 | 0.841 | 0.463 | 0.95 | 0.219 | 0.983 | 0.337 | 0.961 |
| **Triglyceride** | 0.892 | 0.908 | 0.955 | 0.614 | 0.945 | 0.228 | 0.999 | 0.457 | 0.999 |
| **Phospholipid** | 0.820 | 0.792 | 0.835 | 0.589 | 0.853 | 0.232 | 0.977 | 0.259 | 0.974 |

Consistent with this observation, Mander’s coefficient, M1 for eDNA, carbohydrates, triglycerides and phospholipids were significantly reduced in the *madR*::Tn compared to the WT (Table 2) indicating that the loss of MadR significantly reduced ECM colocalization across all the components. The two-way ANOVA combining all the ECM components confirmed a highly significant overall effect (WT vs *madR*::Tn p<0.0001). Mander’s coefficient M2, representing the fraction of ECM signal overlapping with the bacteria showed no significant difference between individual ECM components across the three strains (Table 2). However, two-way ANOVA combining all the ECM components showed a significantly higher M2 in the *madR*::Tn compared to the WT strain (WT vs *madR*::Tn p= 0.0001). This suggests that the ECM components remained attached to the cells rather than distributing throughout the biofilm matrix. The complementation of *madR* restored the Pearson’s r, M1 and M2 values comparable to the WT confirming the changes observed in the *madR* mutant are due to the loss of MadR. The biovolume analysis, normalised to the number of z-slices and the bacterial density showed no significant difference across the strains for any ECM component, suggesting that the disruption of *madR* affects the ECM organisation rather than ECM production (Table S2).

### MadR regulates a lineage specific desaturase in *M. marinum*

To capture changes in transcriptional profiles in *M. marinum* resulting from the disruption of *madR*, we performed RNA sequencing on the WT, *madR*::Tn and *madR*::Tn_C strains. In agreement with previous reports of the *M. smegmatis madR* mutant, the two mycolic acid desaturases encoding genes *desA1* (*MMAR_4856*) and *desA2* (*MMAR_4374*) were significantly upregulated in the *madR*::Tn compared to WT (Fig. 4). The expressions of both genes were restored to comparable levels to WT in *madR*::Tn_C. Interestingly, a *M. marinum* M *desA1* paralogue, *desA1_1* (*MMAR_3704*) was the most strongly upregulated gene in the *madR*::Tn compared to WT.

**Fig. 4.**
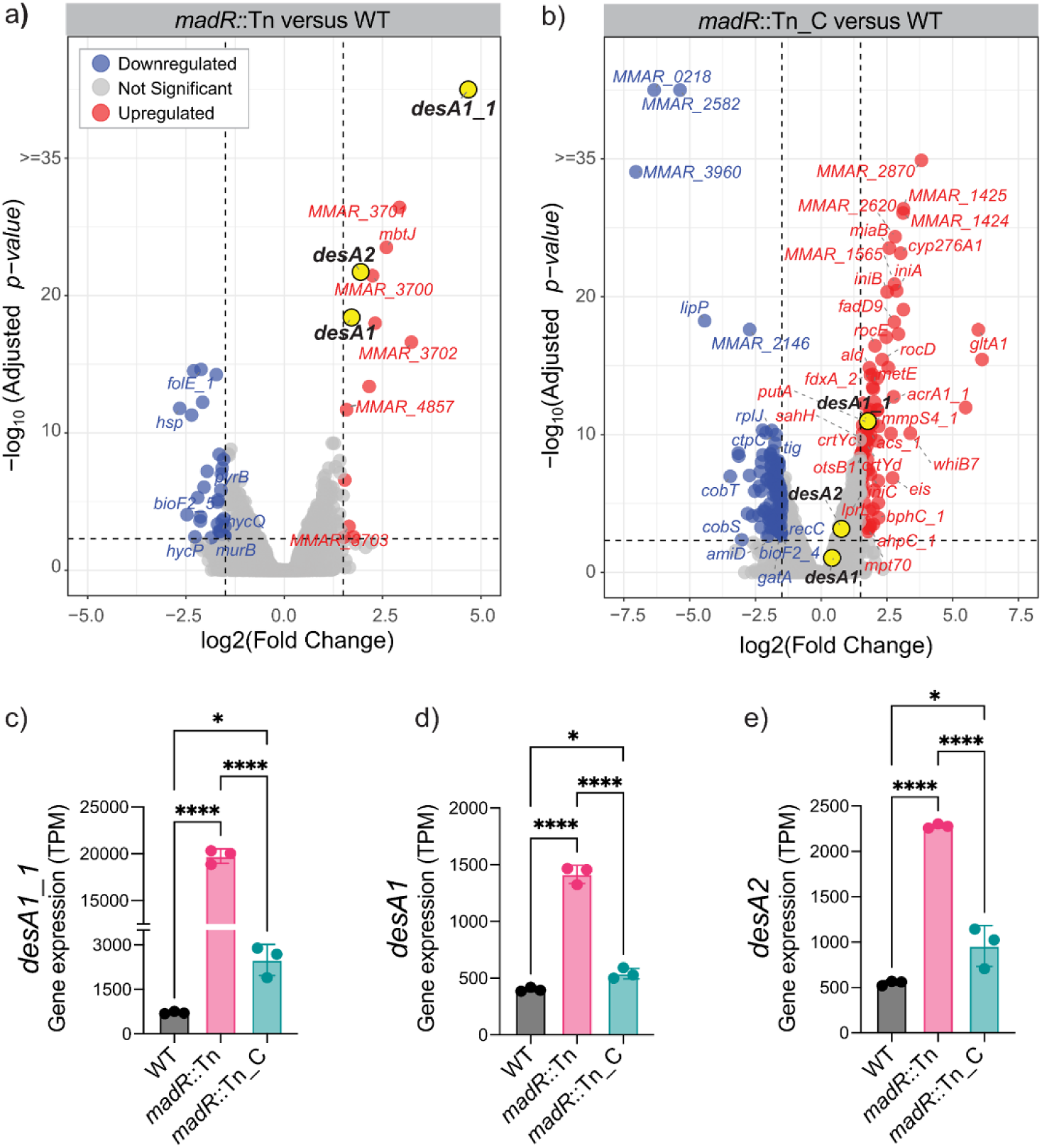
Transcriptomic profiling reveals *madR* dependent regulation of multiple desaturases in *M. marinum* **M.** Volcano plot consisting of all the differentially expressed genes in the *M. marinum* M strains. (a) *madR*::Tn vs WT. (b) *madR*::Tn_C vs WT. The log2 fold change of ±1.5 or more and an adjusted p-value <0.005 were considered as significant DEGs. Upregulated genes are indicated as red dots, downregulated genes are indicated as blue dots, and non-significant ones are represented as grey dots. Expressions of (c) *desA1_1,* (d) *desA1* and (e) *desA2* in *M. marinum* M strains. Data represent mean ± SD, n=3 biological replicates. One-way ANOVA with Tukey’s multiple comparisons, * p<0.05, **** p<0.0001.

Analysis of the neighbouring genes revealed a distinct regulatory context for each desaturase gene. The immediate neighbours of *desA2* (*MMAR_4373, MMAR_4375*) were not significantly differentially expressed suggesting that *desA2* is an isolated direct target of MadR. In contrast, *MMAR_4857*, located 9 bp downstream of *desA1* on the same strand was significantly upregulated in the *madR*::Tn indicating co-transcription. This is consistent with the co-transcription of *desA1* and its neighbour *MSMEG_5774* reported in *M smegmatis* [13]. Furthermore, five genes upstream of *desA1_1*, *MMAR_3699*-*MMAR_3703*, which are transcribed on the opposite strand to *desA1_1* were also significantly upregulated in the *madR* mutant.

To validate these findings, quantitative real time PCR was performed on selected target genes and were normalised to *sigA.* Consistent with RNA-sequencing, *desA1, desA2, desA3* and *desA1_1* were all significantly upregulated in the *madR*::Tn compared to WT. Notably, *desA1_1* showed the strongest upregulation (Fig. S6). Expression of all the target genes were restored in *madR*::Tn_C, confirming MadR mediated regulation. Interestingly, BLAST analysis of *desA1_1* nucleotide sequence revealed that it is conserved in *M. ulcerans, M. liflandii, M. avium, M. kiyosense, M. shinjukuense, M. saskatchewanense* and *M. basiliense* with the closest match to the members of *M. marinum* lineage. *desA1_1* was absent in *M. smegmatis,* the *M. tuberculosis* complex, and in *M. leprae,* suggesting this this additional *desA1*-like gene may reflect a lineage-specific adaptation of the MadR regulon.

### MadR contributes to intracellular survival in phagocytic cells

Given the importance of mycolic acid composition and regulation in host adaptation and virulence [7], we investigated the impact of loss of MadR on the intracellular survival of *M. marinum.* As an opportunistic pathogen of fish and as an environmental mycobacterium, *M. marinum* is proposed to encounter free-living amoeba such as *Dictyostelium discoideum* [33, 34]. These interactions are thought to have contributed to the evolution of its intracellular survival mechanisms and is a host that has been widely used to study mycobacterial host-pathogen interactions [35, 36]. *D. discoideum* phagocytoses bacteria and eliminates them through phagosome maturation, lysosome fusion and degradation, which processes are highly conserved in mammalian macrophages making it a relevant model for studying intracellular survival of mycobacteria [35]. *D. discoideum* was therefore selected as the first infection model for investigating the contribution of MadR in intracellular survival *of M. marinum*. *D. discoideum* cells were infected with WT, *madR*::Tn and *madR*::Tn_C at a multiplicity of infection (MOI) of 10, and the intracellular survival was monitored by CFU enumeration at 0, 24, 48 and 72 h.p.i (hours post-infection) and was expressed as fold change relative to the mean CFU/mL at 0 h.p.i for respective strain (Fig. S7). No significant difference was observed between the survival of the three strains at any timepoint, indicating that the loss of *madR* did not affect the ability of *M. marinum* to survive after engulfment by *D. discoideum*.

We then evaluated the role of MadR in murine macrophages. J774 cells were infected with WT, *madR*::Tn and *madR*::Tn_C at MOI of 2 and intracellular survival was assessed at various time points. Uptake was allowed to occur for 4 h at 37°C, 5% CO_2_ followed by 50 µg/mL gentamicin treatment for 1 h to remove extracellular bacteria. At the initial time point (day 0), *madR*::Tn showed a reduction in the CFU/mL compared to the WT strain indicating reduced uptake or impaired early adaptation. At day 1, intracellular survival of *madR*::Tn was significantly reduced compared to WT. By day 3 post infection, survival of the *madR*::Tn further declined (Fig. 5a). Although prolonged incubation at 37°C, 5% CO_2_ reduced the bacterial survival across all the strains which is consistent with previous reports [37], *madR*::Tn showed a significant reduction in the intracellular survival compared to the WT. Survival rates were restored to levels comparable to WT in the complement strain at all time points. Overall, these data indicate that MadR function impacts intracellular survival within macrophages.

**Fig. 5.**
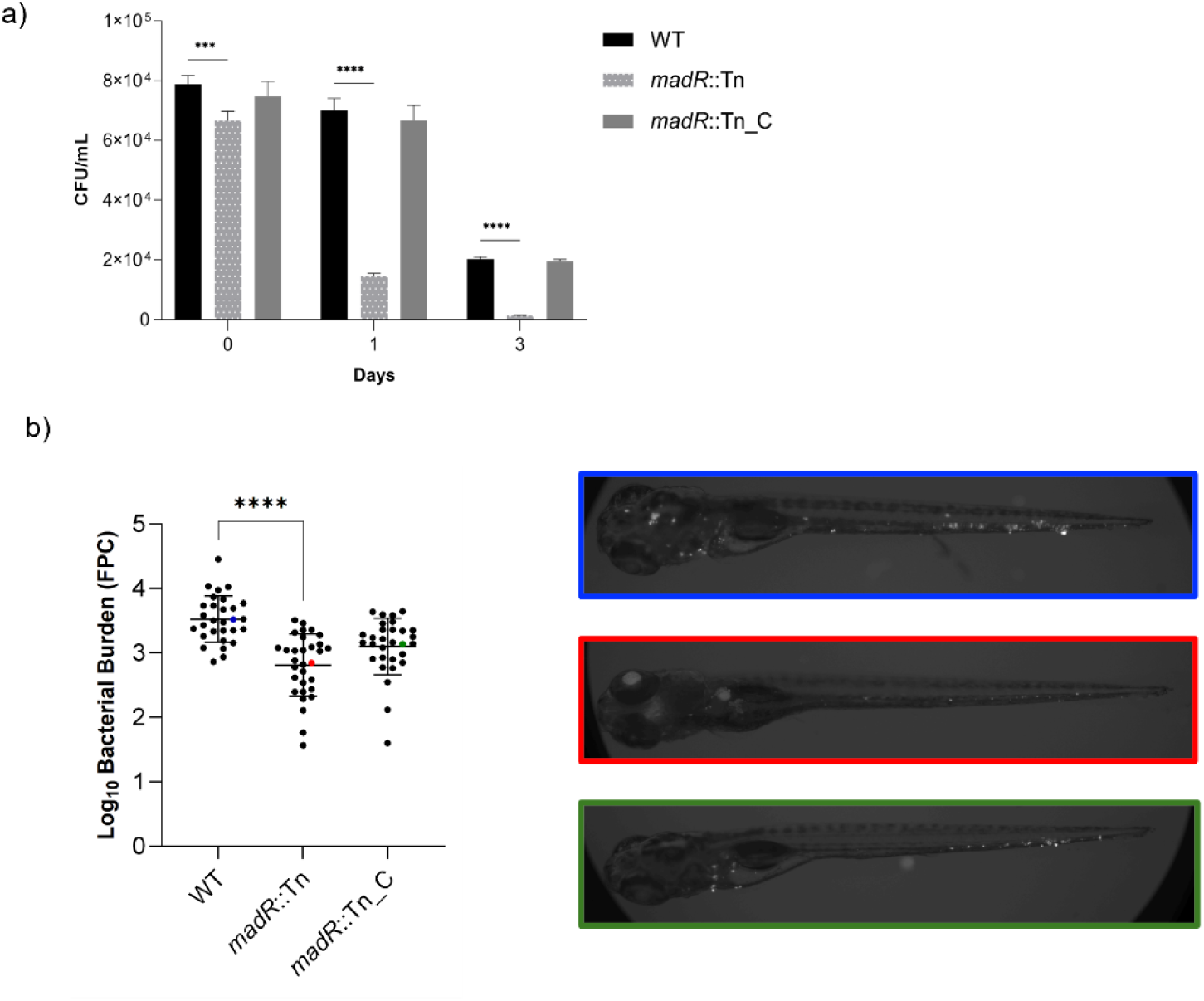
*madR* mediated regulation of mycolic acid desaturation contributes to *M. marinum* M pathogenesis. (a) Intracellular survival of *M. marinum* M WT, *madR*::Tn, and *madR*::Tn_C strains within J774 macrophages. Cells were infected at an MOI of 2 for 4 h followed by 50 µg/mL gentamycin treatment for 1 h to eliminate extracellular bacteria. CFUs were quantified immediately (day 0) or at 1 or 3 days post infection (dpi). Data represent mean ± SD, n=3 biological replicates. Two-way ANOVA with Tukey’s multiple comparison test; *** p<0.001, **** p<0.0001 (b) Zebrafish larvae were injected intravenously via the caudal vein at 2 days post fertilisation (dpf) with single cell suspensions of *M. marinum* M WT, *madR*::Tn and *madR*::Tn_C expressing mWasabi fluorescent protein. The bacterial burden was quantified by fluorescence pixel count (FPC) at 5 dpi (left). Each point represents an individual larva (WT=29, *madR*::Tn=31, and *madR*::Tn_C=30, larvae respectively). Bars show mean ± SD. Data is a representative of n=3 experimental replicates. Ordinary one-way ANOVA on log10 transformed values with Tukey’s multiple comparison test; **** p<0.0001. Representative image of larvae from each group at 5 dpi (right); the corresponding data points are highlighted on the graph (WT-blue, *madR*::Tn-red, and *madR*::Tn_C-green).

### Loss of MadR attenuates *M. marinum* M infection in zebrafish larvae

The further assess the ability the madR::Tn mutant to survive and cause infection in vivo, we used the zebrafish larval model of infection. Zebrafish larvae (2 days post fertilisation) were injected intravenously via the caudal vein with single cell suspensions of *M. marinum* M WT, *madR*::Tn and *madR*::Tn_C strains expressing mWasabi fluorescent protein. Bacterial burdens in infected larvae were quantified by fluorescence pixel count (FPC) at 5 days post infection. *madR*::Tn infected animals had significantly lower bacterial burdens than those infected with the WT strain (Fig. 5b). These data indicate that loss of MadR attenuated the ability of *M. marinum* to establish infection in zebrafish larvae and suggest it plays a critical role in pathogenesis.

## Discussion

Our study establishes MadR as a key regulator of mycolic acid homeostasis in *M. marinum*. While MadR was previously characterized as a transcriptional repressor of desaturases *desA1* and *desA2* [12] in *M. smegmatis* [13], our findings from *M. marinum*, a closely related model organism for studying *M. tuberculosis* pathogenesis, show that this regulatory role is conserved and has significant consequences on bacterial fitness. Consistent with the previous findings in *M. smegmatis* [13], loss of *madR* resulted in the accumulation of unsaturated mycolic acid species across all three subclasses. These data suggest that there is an elevated turnover of mono- and di-unsaturated mycolates, which are precursors of the α-, methoxy- and keto-mycolates that result from modifications across these double bonds by enzymes that include cyclopropane synthases. Loss of repression of *desA1*, *desA2* and *desA1_1* in the mutant strain increases the amount of mono- and di-unsaturated mycolates above the rate by which subsequent modification enzymes produce the three subclasses of mycolates in *M. marinum*. Mycolic acids are one of the major determinants of mycobacterial cell surface hydrophobicity, and their composition directly affects the physical properties of the outer membrane [17]. The increased content of unsaturated mycolates (missing modifications of cyclopropanation, methylation or keto group) may disrupt packaging of the outer mycomembrane [38].

The altered mycolic acid desaturation levels had an impact on cell envelope properties in the *madR*::Tn mutant, resulting in a less hydrophobic surface, and increasing sensitivity to cell envelope stress induced by SDS. The mutant was also less resilient to oxidative stress and prolonged hypoxia. The increased susceptibility of the mutant to prolonged hypoxia suggests that the control of mycolic acid desaturation by MadR likely contributes to survival under conditions encountered during dormancy. Interestingly, sensitivities to RIF and INH had opposite outcomes, with susceptibility to the former increasing, and that to INH decreasing. Previous studies have shown that regulatory mechanisms that contribute to altered cell envelope permeability restrict access of high-molecular-weight antibiotics, and was likely the cause of increased susceptibility of the *madR* mutant to RIF, but not INH [39].

The MadR regulon in *M. marinum* M is wider than what is previously reported for *M. smegmatis* [13]. In *M. marinum* M, *desA1* and *desA2* were similarly upregulated, consistent with the core MadR regulated targets identified in *M. smegmatis* and the predicted regulon in *M. tuberculosis* [12, 40, 41]. Although the predicted *M. tuberculosis* MadR (Rv0472c) regulon has additional target genes such as *Rv0456A*, *fdxC*, *Rv1178*, *tgs1*, and *Rv3131*, limited overlap was observed within our *M. marinum* M RNAseq dataset, suggesting possible species specific or condition dependent regulatory differences. Notably, *desA1_1* (*MMAR_3704*) was identified as the most strongly derepressed gene in the mutant, in the entire dataset. To our knowledge, *desA1_1* (*MMAR_3704)* has not been previously reported as a MadR regulated target and apparent restriction of *desA1_1* homologues to a subset of slow growing mycobacteria and their absence in the *M. tuberculosis* complex, *M. leprae* and fast-growing species such as *M. smegmatis* and *M. abscessus* suggest that its distribution may not correlate directly with pathogenicity. A comparative genomic study predicted *desA1_1* and its *M. ulcerans* (*MUL_3646)* orthologue, together with the adjacent upstream gene (*MMAR_3705* and *MUL_3647*), are DosR targets [42]. Additionally, a transcriptomic study of *M. marinum* under normoxic and hypoxic conditions showed a 7-fold induction of *desA1_1* and a 4-fold induction of *devR* (*MMAR_1516*) combined with a significant downregulation of *madR* (hypoxia/normoxia ratio 0.55) [23]. Together, these studies raise the possibility that MadR and DevR may act together to regulate *desA1_1* under hypoxia. Moreover, a conserved MadR operator motif was identified by MEME analysis [43, 44] in the upstream region of *desA1*, *desA2* and *desA1_1* that shares significant similarity with the Rv0472c binding sequence (identified by ChIP-seq site in *M. tuberculosis*) [41, 45] (TOMTOM p=2.30×10^-3^, Fig. S8). The upregulation of *desA3* observed in the qRT-PCR, in the absence of a clear conserved operator sequence point towards an indirect secondary regulation or a compensatory response to the altered lipid homeostasis [46]. All together, our findings suggest an expanded MadR mediated regulatory network in *M marinum* M.

Given the role of mycolic acids in fine tuning the ability of mycobacteria to survive in hostile environments [47], changes in mycolate saturation levels had interesting consequences during infection. Surprisingly, the loss of MadR did not result in a significant change in pathogenesis in *D. discoideum*, confirming results from genome-wide mutational studies of *M. marinum* M in *D. discoideum* [48]. This contrasts with the significant intracellular survival defect of the *madR* mutant in the J774 murine macrophages observed in the present study. Although, infection in the social amoeba, *D. discoideum* typically recapitulates most of the intracellular infection stages [49], the infection strategies employed by the bacteria may depend on the host species and that mammalian macrophages have more specialized antimicrobial pathways thereby providing a better containment mechanism compared to the amoeba [50, 51]. The *madR* mutant was also attenuated in zebrafish larvae, indicating that MadR may play an important role in survival in a vertebrate host, extending the phenotype from macrophage cell lines and suggesting MadR contributes to the ability of mycobacteria to withstand host innate immune defences [52]. These findings also support the hypothesis that the dynamic remodelling of mycolic acids may be an important part of the early adaptation during infection [12, 13]. Together, our studies on *M. marinum* highlight a role for the control of mycolic desaturation by MadR in the cell wall structure of mycobacteria, and consequently its ability to survive in macrophages and in zebrafish larvae.

## Materials and methods

### Plasmids, Strains and culturing parameters

The planktonic *M. marinum* M strains were grown in 7H9 media (Middlebrook) supplemented with 10% oleic acid-albumin-dextrose-catalase (OADC) (BD Difco), 0.05% Tween-80 (Sigma), and 0.2% glycerol (Fisher Scientific) (7H9OADCG) at 30°C with appropriate antibiotics unless otherwise stated. The *Escherichia coli* strain Top10 (IBA) was used for cloning and were cultured in Luria Broth (LB) (Difco) supplemented with appropriate antibiotics. LB agar was used as the solid media to grow *E. coli* and was prepared by adding 1.5% agar (Fisher Scientific) to LB before autoclaving and for *M. marinum* 7H10 agar (Middlebrook) supplemented with 10% OADC (BD Difco) and 0.2% glycerol (7H10OADCG) was used. The antibiotic concentration used for *M. marinum* M *and E. coli* strains were 25 μg/mL and 50 μg/mL of kanamycin (Sigma-Aldrich) and 75 μg/mL and 150 μg/mL of hygromycin (Invitrogen) respectively, unless otherwise stated.

### Construction of the complementation plasmid

The complementation construct was made using the coding sequences of *MMAR_0797* together with approximately 400 bp upstream and 25 bp downstream flanking regions to incorporate the native promoter and terminator regions. The respective regions were PCR amplified from genomic DNA and cloned into the integrative mycobacterial vector pMV306 using XbaI and HindIII restriction sites. Construct was confirmed by Sanger sequencing. All the plasmids, strains and primers used in this study are listed in Tables S3, S4 and S5 respectively.

### Isolation, Labelling, and Characterisation of Lipids

Mid-log *M. marinum* M cultures (OD_600_ of 0.5) were radiolabelled with ^14^C-acetic acid (PerkinElmer, 1 mCi/mL) and incubated at 30°C for 48 h before harvesting. Extraction of FAMEs and MAMEs, and subsequent two-dimensional TLC analysis were carried out as previously described [19].

### Culture of *M. marinum* for growth curves

Mid-log *M. marinum* M cultures were diluted to an OD_600_ of 0.01 in fresh media and incubated at 30°C shaking at 180 rpm. The growth was assessed for 20 days at specific time points by CFU enumeration and OD_600_ measurement.

### Survival under nutrient starvation

Mid-log *M. marinum* M cultures (OD_600_ of 0.5) were washed twice with 1× PBS (Oxoid) and were resuspended in 1× PBS supplemented with 0.05% tyloxapol (Sigma) and incubated at 30°C shaking at 180 rpm. The survival was assessed for 13 days at specific time points by CFU enumeration and OD_600_ measurement.

### Hydrophobicity assays

Congo red binding assays and hexadecane partitioning assays were performed as described [17] with minor modifications. For Congo red assay, *M. marinum* M strains were grown on 7H10OADCG plates containing 100 µg/mL Congo red (Sigma) at 30°C for 7 days. The bacterial cells were collected and washed with distilled water until the supernatant ran colourless and dried to determine the dry cellular mass. The bound Congo red was extracted using DMSO (Sigma) (extracted twice and pooled). The pooled extracts were dried, resuspended in DMSO and the absorbance was measured at 488 nm. The Congo red binding was expressed as the absorbance at 488 nm divided by the dry cell mass in mg. For hexadecane partitioning assay, mid-log phase *M. marinum* M strains were washed twice with Phosphate Urea and Magnesium buffer (PUM) and resuspended in PUM buffer to an OD_600_ 0.7. 3 mL of the suspended bacteria were mixed with 2.4 mL hexadecane (Sigma), vortexed for 1 min and incubated at 37°C for 8 min, followed by the incubation at 22°C for 15 min (for phase separation). The OD_600_ of the aqueous phase was measured and the hydrophobicity index was calculated by dividing the OD_600_ of the aqueous phase by the OD_600_ of initial bacterial suspension (OD_600_ 0.7) expressed as the percentage. The resulting values were subtracted from 100 for graphical representation.

### Survival under hypoxia

Survival under hypoxia was performed using the modified Wayne model in 96-well format as previously described [53]. Briefly, *M. marinum* M cultures were grown to mid-log phase before diluting to 0.02 OD_600_ and transferring 200 µL into each well in 96-well plates. The cultures were then lined with 50 µL mineral oil to prevent gas exchange and the plates were incubated at 30°C. Oxygen depletion was confirmed by the decolouration of the methylene blue indicator (final concertation 0.025%) in the control wells in hypoxic conditions (day 5). Bacterial viability was determined by the CFU enumeration at various time points over 68 days.

### Disk diffusion assays

Disk diffusion assays were performed as previously described [54], with modifications. Briefly, the mid-log *M. marinum* M culture was mixed with 0.7% soft agar supplemented with 10% OADC and 0.2% glycerol and overlayed onto 7H10OADCG to form a bacterial lawn. 10 μL of the indicated concentrations of SDS or H_2_O_2_ were spotted on to the 6 mm Whatman filter paper discs placed on the solidified bacterial lawn and the plates were incubated for 7 to 8 days at 30°C after spotting to form the zones of inhibition.

### Antibiotic susceptibility assay

Antibiotic susceptibility was assessed using resazurin microplate assay as previously described [13], with modifications. Briefly, the mid-log *M. marinum* M cultures were adjusted to 0.01 OD_600_ and added 1:10 dilution to a black clear bottom 96-well plate (Greiner Bio-One) containing two-fold serial dilutions of INH or RIF. The final volume was 100 μL per well. Plates were then incubated at 30°C for 3-4 days before the addition of resazurin (7.5 µL from 0.02% stock) and 0.05% Tween-80. Fluorescence was measured using a CLARIOstar plate reader (BMG Labtech) at an excitation wavelength of 560 nm and an emission wavelength of 590 nm. IC_50_ values were determined from dose-response curves fitted in GraphPad Prism 9.

### RNA isolation and Quantitative real time PCR

For quantitative real-time PCR (qRT PCR) *M. marinum* M cultures were grown to mid log phase and were used for RNA extraction. Direct-zol RNA miniprep kit (Zymo) which has in-column DNase treatment was used for RNA extraction following the manufacturer’s instructions. cDNA was synthesised from 500 ng total RNA using the iScript cDNA synthesis kit (Bio-Rad) according to the manufacturer’s instructions. Quantitative PCR was performed using PowerUp SYBR Green master mix (Applied Biosystems) on AriaMx real-time PCR (Agilent) instrument. Gene expression was normalised to *sigA* and relative expression (to WT) was calculated using 2^ΔΔCq^ method [55]. Primers used for the assay are listed in Table S5.

### Processing and analysis of RNA-Seq data

*M. marinum* M cultures were grown to mid log phase and the cells were harvested by centrifuging at 4000 rpm for 10 min. RNA extraction was performed as previously described [56]. All samples were prepared using the Illumina Stranded Total RNA Prep, Ligation with Ribo-Zero Plus kit (Cat. #20040529; Illumina, San Diego, CA) to deplete ribosomal RNA. The quality and purity of RNA samples were assessed using an Agilent 2100 Bioanalyzer (Agilent Technologies, Santa Clara, CA). Libraries were sequenced on an Illumina NextSeq 2000 instrument using NextSeq 1000/2000 P1 Reagents (Cat. #20050264; Illumina, San Diego, CA). Paired end 100 bp reads were evaluated for technical quality using FastQC following standard Illumina filtering protocols. Raw FASTQ files were processed with the R package DuffyNGS (version 4 [57]). Briefly, reads underwent a two-stage alignment pipeline: (i) pre-alignment to filter out residual non-coding transcripts (e.g., rRNA), and (ii) genomic alignment against the *Mycobacterium marinum* M reference genome (Genome assembly ASM1834v1, NC_010612.1) using Bowtie2 [58] in “very-sensitive” mode. Genomic BAM files were converted to strand-specific read depth wiggle tracks at single-nucleotide resolution, accounting for both uniquely and multiply mapped reads. Gene transcript abundance was calculated by summing total reads within annotated gene boundaries to generate raw read counts. Differential expression analysis was performed on raw read counts using DESeq2 [59]. For visualization in GraphPad Prism, raw counts normalized to Transcripts Per Million (TPM) were used.

### Biofilm growth on Poly-L-Lysine-coated coverslips and polystyrene surfaces

Biofilms were grown as previously described [60], with modifications. Mid-log *M. marinum* M cultures were washed twice with Sauton’s media before inoculation in Sauton’s media without any antibiotics to remove detergent, and biofilms were grown in 6 well polystyrene plates (Greiner Bio-One) at 30°C for 5-7 weeks. For confocal microscopy, poly-L-lysine-coated (12 mm diameter, Corning, Merck Life Science) coverslips were placed into 6-well plates prior to the inoculation and recovered carefully after biofilm maturation for further processing.

### Confocal laser scanning microscopy (CLSM)

Biofilm samples grown on poly-L-lysine-coated coverslips were stained as previously described [31], with 4% formaldehyde treatment for 30 min for fixing the cells followed by 1× PBS wash and staining as described in (Table S6). Samples were washed with 1× PBS in between each stain to remove the residual stain and the samples were airdried after staining. The samples were images within a few days of sample preparation.

Images of biofilms were acquired on a Leica DM18-CS confocal microscope (Birmingham Advanced Light Microscopy (BALM) facility, University of Birmingham) using 20×/0.75 NA dry objective and Leica application suite X software v4.8.2. The parameters are listed in Table S1. The images were captured as z-stacks with 2 µm z-step. Channels were acquired sequentially to minimise spectral bleed through. Z-stacks were processed using Fiji (ImageJ 2.16.0/1.54p). 3 biological replicates selected randomly were used for further analysis. Colocalisation analyses were carried out using JACoP plugin which generated Pearson’s correlation coefficient and Mander’s coefficients (M1 and M2) (manual threshold). Biovolume analysis was measured as the percentage area of the fluorescent signal per matrix component, which was normalised to the number of z-stacks and to the mWasabi signal. Volume reconstructions were generated using the volume viewer plugin.

### Macrophage infection assay

J774 macrophage stocks were kindly provided by Dr Hung-Ji Tsai, University of Birmingham. Macrophage infection assays were performed using a previously described protocol [61], with minor modifications. Briefly, J774 macrophages were maintained at 37°C with 5% CO_2_ in Dulbecco’s modified Eagle medium (DMEM) (Gibco, 41965-039) supplemented with 10% fetal bovine serum (FBS) (Gibco, 30535-159). The experiments were conducted in 24-well plates with 5×10^4^ cells/well. The cells were allowed to adhere for 24 h. *M. marinum* M strains were grown to mid log phase. The cultures were washed twice with 1× PBS and resuspended in DMEM-FBS media. The bacterial suspensions were then passed through 26-gauge needle four times followed by centrifugation at 100 × g to remove the clumps. The supernatant was carefully collected to proceed with infection. Macrophages were infected at a multiplicity of infection (MOI) of approximately 2 and incubated at 37°C, 5% CO2 for 4 h for the infection to proceed. The cells were then washed three times with 1× PBS and incubated with DMEM-FBS media containing 50 µg/mL gentamicin for 1 h to remove the extracellular bacteria. Following this, the infected cells were washed thrice with 1× PBS. For the day 0 time point, cells were lysed immediately after the washing. For the later time points, fresh media containing 10 µg/mL gentamicin (Sigma) was added and incubated at 37°C, 5% CO2. At designated time points, cells were lysed using 0.1% Triton X-100 (Merck). Serial dilutions were plated onto Middlebrook 7H10 agar supplemented with 10% OADC and 0.2% glycerol. Plates were incubated at 30°C for approximately 7 days.

### Zebrafish larvae infection assay

#### Single Cell Suspension Generation

Single cell suspensions (SCS) of *M. marinum* M strains were prepared as previously described, with modifications [62]. Specifically, the pellet was resuspended in 10 mL and aspirated and ejected 20 times using an 18-gauge × 1.5" blunt needle and twice with a 27.5-gauge × 0.5" hypodermic needle. This sample was transferred to a new 50 mL conical tube and 40 mL 7H9+OADS (sodium oleate, albumin, dextrose, NaCl, no Tween) was added and the sample mixed. Large clumps were pelleted by centrifugation for 10 minutes at 50 × g at RT. The supernatant was gravity filtered through a sterile 5 μm filter to isolate single cell bacteria. Filtrates were centrifuged at 3000 × g for 10 min at RT, the supernatants discarded, and the pellet resuspended in an appropriate volume (approximately 1 μL per 1 mL of original culture). All other steps were performed as described.

### Fish Husbandry

Zebrafish husbandry and experiments were performed in compliance with guidelines from the UK Home Office. Lines were maintained in buffered reverse osmotic water systems. Fish were fed at least twice daily a combination of dry feed and brine shrimp and were exposed to a 14 h light, 10 h dark cycle to maintain proper circadian conditions.

### Larval Injections

Infections were performed as previously described [62] but 16-24 h post fertilisation larvae were transferred into 0.5×E2 media (7.5 mM NaCl, 0.25 mM KCl, 0.5 mM MgSO_4_, 75 µM KH_2_PO_4_, 25 µM Na_2_HPO_4_, 0.5 mM CaCl_2_, 0.35 mM NaHCO_3_, pH 7.4) containing 0.003% 1-phenyl-2-thiourea (PTU) (Sigma).

### Imaging of zebrafish larvae

Imaging of zebrafish larvae and quantification of bacterial burdens was performed at 5 days post infection (dpi) as previously described [62].

### Dictyostelium discoideum infection assay

*D. discoideum* infection assays were performed using a previously described protocol [63], with minor modifications. *D. discoideum* AX2 strain was maintained in HL5c medium containing glucose and supplemented with vitamins, microelements (Formedium, Hunstanton, UK) and the antibiotics streptomycin (100 µg/mL) and penicillin (100 U/mL). For assessing the survival of *M. marinum* M strains in *D. discoideum*, bacteria were grown to mid-log phase and were harvested by centrifuging at 3700 × g for 20 min. The pellets were resuspended in HL5c medium without antibiotics. Bacteria were added at an MOI of 10 to the confluent monolayer of *D. discoideum* (2 × 10^7^) and centrifuged at 300 × g for 10 min at 25°C. The plates were turned 180° and the centrifugation step repeated, before resting for 15 min at 25°C. After removing the supernatant, *D. discoideum* monolayer was washed multiple times to remove the extracellular bacteria. The amoeba was harvested, diluted and seeded in 6 well plates with 5 µg/mL streptomycin in the media and incubated at 25°C. For enumeration of bacilli, *D. discoideum* were harvested by gently scraping and by centrifugation at 1500 × g for 10 min, followed by lysis using 0.1% Triton X-100 in water. Serial dilutions were plated onto 7H11 agar supplemented with 5% OADC.

### Mass spectrometry

Each MAME subclass was purified by preparative TLC on silica gel until a single spot was obtained. The molecular species of each MAME subclass were analysed by MALDI-TOF/MS using an ultraflexXtreme (Bruker Daltonics, Tokyo, Japan), as previously described [47, 64]. Briefly, the purified MAME was dissolved in chloroform at a concentration of 1 mg/mL, and a 1 µL droplet of the sample was applied directly to the target plate, followed by the addition of 1 µL of matrix solution (2,5-dihydroxybenzoic acid in chloroform/methanol, 1:1 v/v, 10 mg/mL). MAMEs were analysed in positive-ion mode using an accelerating voltage of 20 kV.

## Acknowledgements

A.P.J. was funded by a PhD studentship from the Darwin Trust of Edinburgh. A.B. acknowledges past and present grant funding from the Biotechnology and Biological Sciences Research Council (NSF-BBSC BB/N01314X/1 and BB/Y006593/1). N.F. was funded by a JSPS KAKENHI Grant Number JP20K05899, JP23K06554, and AMED Grant Number JP25wm0225028, JP24fk0108701, JP26fk0108705. We thank L. Ramakrishan for providing *M. marinum* M and *madR*::Tn strains and K. Takaki for shipping them. GRS and REB were funded by NC3Rs grant NC/M002012/1 and BBSRC grant BB/W016613/1.

